# Intervention in social tension: a potential aggression prevention strategy in Asian elephants

**DOI:** 10.64898/2026.12.17.773479

**Authors:** Sofia Vilela, Raman Sukumar, Shinya Yamamoto

## Abstract

Conflict management has been increasingly investigated in species beyond humans. Policing is considered an advanced form of social management and conflict regulation offering insights into the social cognition and emotional processes underlying the sociality of the species. However, research into policing has largely been limited to primates and a few other species. Investigating policing-like strategies across a broader range of taxa can contribute to comparative research on aggression, social regulation, and conflict management. This study aimed to investigate conflict management in wild Asian elephants by evaluating social tensions defined here as fearful displays triggered by another individual’s actions (e.g. aggressive walking). We examined whether interventions by previously uninvolved individuals, specifically by initiating a new tension with one of the individuals involved in an ongoing social tension, reduced the likelihood of escalation into overt aggression. We also tested whether these interventions were more directed at the initiator of the social tension than at the receiver. Behavioural observations using videorecording were conducted during 2023-24 on a free-ranging population of Asian elephants at Bandipur National Park, India. Individual identification was performed and posterior video-coding of 30 hours of footage was conducted to document agonistic and submissive social behaviours between individuals. Bayesian analyses were conducted on the 72 social tensions recorded. Results showed that interventions through tension by bystanders on ongoing tensions substantially reduced the odds of aggression by nearly 93%. Bystanders tended to target the initiators of tension more often than the receivers, though this effect did not reach statistical significance. Overall, findings suggest that interventions from bystanders may contribute to conflict control in the population, preventing tension to escalate into aggression. This study contributes to comparative research on conflict management and brings initial insights on the aggression regulation strategies in wild Asian elephants.

## Introduction

How a given species manages social conflicts offers valuable insights into its social complexity and may reflect elements of its cognitive and affective machinery. Policing the conflicts of others represents a particularly interesting phenomenon for examining conflict management strategies and social cognition (Frans de Waal, 2000). However, this mechanism appears to be rare among animals, and existing studies on vertebrates have largely focused on primates (Tajima and Kurotori, 2010; von Rohr et al, 2012; Beisner and McCowan, 2013). Expanding such research to other candidate species, especially highly social species with superior cognitive abilities such as elephants, could shed light on the mechanisms and evolutionary pressures underlying social regulation, while deepening our understanding of elephant sociality.

Frans de Waal (2000) defined policing and pacification as “high ranking individuals adopting a control role, breaking up fights or systematically protecting the weak against the strong”. Conflict control is crucial for highly social individuals to achieve their shared interests and make the species’ investment in sociality worthwhile (Flack and de Waal, 2000). In primate research, pacifying and impartial interventions aiming at stopping ongoing fights are typically regarded as forms of policing and conflict control. A study on rhesus macaques suggested that partial agonistic support may also serve a prosocial policing function that maintains group stability, as it was associated with lower group-level conflict, low cost for higher-ranking interveners and frequently did not confer additional “selfish” benefits to the intervener (Beisner and McCowan, 2013). Additionally, support of subordinates or victims has previously been interpreted as serving a similar function of conflict control (Boehm, 1994; Singh and Boomsma, 2015).

While policing is usually associated with attempts to stop ongoing aggression (von Rohr et al, 2012), we propose that social tensions are often overlooked. Tension between individuals, such unresolved issues between a certain dyad, are often expressed through subtle behavioural displays related to fear. For instance, following a fight, tension almost persists between the former combatants, particularly in the absence of reconciliation. In line with this thinking, interestingly, Romero et al. (2011) discussed the possibility that post-conflict affiliation from an uninvolved bystander with aggressor may be part of policing strategies aiming at reducing the spread of aggression. Furthermore, we consider that social tension can arise even without preceding physical aggression, manifesting instead through subtle agonistic displays and/or fearful reactions. These non-aggressive contexts may offer valuable opportunities to investigate third-party behavioural responses, as detecting such subtle disagreements requires greater sensitivity from bystanders. Despite this, current research on policing has rarely considered such social tensions.

In vertebrates, in the context of social conflict, policing has been investigated mostly in primate species, such as chimpanzees (von Rohr et al, 2012), rhesus macaques (Beisner and McCowan, 2013), pigtailed macaques (Flack et al, 2005;2006) and captive Bornean orangutans (Tajima and Kurotori, 2010), while interventions on fights have also been explored in some non-primate species such as plain zebra and fallow deer (Schilder, 1990; Jennings et al, 2009; 2011). To date, no studies have explored conflict control through tension intervention in elephants. Interestingly, Plotnik and de Waal (2014) reported that captive Asian elephants reassured conspecifics in distress, suggesting sensitivity to others’ emotional states. In addition, an experimental study reported that Asian elephants could understand when they need the help of a conspecific in a cooperative task, suggesting advanced cognitive abilities in a collective context (Plotnik et al, 2011). In free-ranging conditions, Asian elephants live in multi-tiered societies where groups are female-bonded, while males typically disperse, and exbibit a fission-fusion organization (Sukumar, 1989; Vidya and Sukumar, 2005; Nandini et al, 2017; 2018). A previous study reported that our elephant population in southern India showed reasonable levels of inter and intra-clan agonism suggesting that the fission-fusion dynamics are insufficient to avoid social conflicts (Gautam and Vidya, 2023) and points toward the need of more strategies for conflict control. Further, research on wild populations of Asian elephants showed that they have intricate social networks (de Silva and Wittemyer, 2012; Nandini et al, 2018) as well as complex agonistic and dominance relationships (de Silva et al, 2017, Gautam and Vidya, 2023; Nandini et al, 2025). In this manner, elephants are interesting candidates to explore the existence of a normative sense due to their highly social nature, cognitive abilities and complex social organization with adaptive capacity.

This study aimed to examine social conflict control in free-ranging Asian elephants. We hypothesized that, during social tensions, the interventions through tension by uninvolved bystanders – here termed interventive tension - may function as an aggression control strategy, potentially analogous to the phenomenon traditionally referred as “policing”. We predicted that interventive tensions by previously uninvolved bystanders in ongoing social tensions would reduce the likelihood of escalation into aggression. Furthermore, we predicted that these interventive tensions would be more directed at the initiator of the ongoing tension than toward the receiver.

## Methods

### Study area

Field work was conducted at Bandipur National Park and Tiger Reserve (Karnataka State), part of the contiguous forests of the Nilgiris Biosphere Reserve in southern India, during the dry season, in April-June, 2023 and in March-June, 2024. Bandipur National Park is characterized by tropical moist deciduous and dry deciduous forests interspersed with patches of dry thorn and grasslands (Pascal, 1988; Karanth and Sunquist 1992). The elephant population is estimated at approximately 1025 elephants in an area of 906 km^2^ (Government of India, 2017). During the dry season, typically mid-December to early June, the backwaters of the Kabini reservoir, along the Kabini river in the north of the park, recede, exposing open grasslands surrounded by forest (Vidya et al, 2014). All observations were conducted in this area, where large congregations of elephants gather, primarily to drink water and feed on fresh grass.

### Data collection

Behavioural observations using three synchronized video-cameras (models: 4k Sony FDR-AX45A; Sony HDR-CX680) were conducted on wild elephants by the Kabini reservoir between 06:30AM and 6:00PM according to field permits, with most of observations concentrated within the period 10AM-17:30PM. After encountering an aggregation of elephants, all individuals were followed and data was collected continuously for as long as possible up to a maximum of three hours. Individuals were considered to be in association when they were within approximately 50-100m of one another and showed coordinated movement (as in Nandini et al, 2018).

### Individual identification

Detailed photos were taken on the individuals observed and were crossed-checked with records from different days to compare physical characteristics and attribute individual identifications (Vidya, 2014). Individuals were also categorized into age classes [i.e. Calf (<1 year), Juvenile (1-5 years), Sub-adult (5-15 years), Adult (>15 years)] using physical features such as skull size, skin folds and buccalcavity (Sukumar 1989, Vidya et al, 2014) and by comparing the perceived heights with those of a full-grown female, following to the Field Key for ageing elephants (Arivazhagan and Sukumar, 2008; Varma et al, 2012).

### Definitions

Tensions were divided into tensions without prior aggressions (TS) and tensions after aggressions (TC).

A social tension without prior social conflict (TS) was defined as an individual (receiver) performing a submissive display (e.g. retreat; show the back) in response to another individual’s (initiator) behaviour (e.g. aggressive walking, touch genitalia), following the ethogram (Table 1).

**Table 1.** Ethogram of tension-related behaviours collected in the study. Behaviours are categorized as either tension initiation and tension receiving, with corresponding names and descriptions.

| **Behaviours** | **Definition** |
|---|---|
| **Tension initiators** |  |
| Threat posture | The individual adopts a tense, upright stance directed toward another individual, with head raised or held forward |
| Displacement | An individual approached another in a fast motion pace inducing the other to move away |
| Aggressive walking | The elephant walks directly and deliberately toward another individual, usually the chin is held up and ears can be slightly spread |
| Subtle push | An individual slightly presses its body or head into the back or side of another elephant |
| Dominant rubbing | The individual rubs the body against another individual’s body in a more aggressive manner often inducing the recipient to retreat, freeze or show the back |
| Inspect genitalia | Touching the genitalia of another individual in a more aggressive manner often inducing the recipient to retreat, freeze or show the back |
| **Tension receivers** |  |
| Freezing | An elephant takes an alert and still state while standing as another individual approaches. The individual may adopt body postures making the individual appear small (e.g. head below the level of shoulder blades) |
| Displaced | The individual moves and leaves his/her location in consequence of the fast approach of another individual |
| Retreat | The elephant adopts body postures making the individual appear small (e.g. head below the level of shoulder blades), walking away while looking to the dominant individual |
| Show the back | The individual turns the back to the individual who is getting closer |

A social conflict was defined as an aggressive interaction (Table 2) from individual A (aggressor) to individual B (victim). Aggressions were considered as agonistic interactions with the potential to injure the other (e.g. kick, bite, tail pulling, aggressive push).

**Table 2.** Ethogram of aggressive behaviours collected in the study. It includes the name and description of each behaviour.

| **Behaviours** | **Definition** |
|---|---|
| Kick | The individual uses one of the legs to hit another individual |
| Bite | The individual uses the mouth to grasp or clamp down on another individual’s body part, applying pressure with the jaws or teeth |
| Tail pulling | Aggressively grabbing and pulling other elephant’s tail, often with attempts to bite |
| Aggressive push | An individual violently presses its body or head into the back, side, head or trunk of another elephant |
| Trunk hit | An individual vigorously smacks another elephant with trunk |
| Charge | Moving towards other individual with the head held high, pace usually quickens as individual gets closer to the target elephant |
| Chase | An individual rushes and runs after other elephant, usually after an initial aggression or tension |

A tension after a social conflict (TC) was defined as the period following the end of the exchange of aggressive interactions. In these cases, tension was considered between previous victims and aggressors.

### Behavioural sampling during social tension

Video recordings were analysed to document the social interactions during contexts of social tension using Behavioral Observation Research Interactive Software (BORIS) [v 8.20.4 (Friard and Gamba, 2016)]. For video-coding, only data collected in the second field season were used, as these video recordings had improved quality. Furthermore, preference was given to footage with better visibility to enable detailed sampling of identified individuals. Social conflicts and social tensions were considered only between females aged 10 years or older, as at this age they are typically reproductively mature (Vidya and Sukumar, 2005; Nandini et al, 2018). At the onset of a tension episode, either TS or TC, a 5-min focal sampling block on the initiator (or previous aggressor) and receiver (or previous victim) of the tension started in order to record all-occurrences (Altmann, 1974) of social interactions between the focal subjects and other individuals. If a new tension occurred between the same dyad within 1 min, it was considered as part of the previous tension. If a new tension was initiated by one of the focal individuals against a new individual, a new 5-min focal sampling block was started for each of the individuals involved. When a bystander initiated a tension against either focal individual within the 5-min block, this was recorded as interventive tension, and a new 5-min focal sampling block was performed on each of the individuals involved (i.e. the bystander as the new tension initiator and its receiver). When an aggression (or renewed aggression) occurred within the sampling period involving any focal subjects, a new tension sampling block started once the individuals ceased exchanging aggressive behaviours.

### Data analysis

Rstudio [v 2024.09.0 (R Core Team, 2021)] and R [v 4.2.2. (Posit team, 2022)] were used to carry out all statistical analyses. The complete outcomes of all models are provided in the supplementary material.

### Prediction 1: Does interventive tension by bystanders decrease the likelihood that social tensions escalate into aggression?

A Bayesian generalized linear mixed model (GLMM) with a Bernoulli response (brms package) was used to assess the effect of interventions on aggression, with dyad included as a random effect. Predicted probabilities of third-party intervention were visualized using model-based estimates and 95% credible intervals derived from the Bayesian GLMM. Dyad-level random intercepts were then extracted from the Bayesian generalized linear mixed model to estimate baseline probabilities of aggression for each dyad. Posterior means and 95% credible intervals of the random intercepts were transformed to the probability scale using the inverse logit function.

Additionally, a follow-up Bayesian GLMM with a Bernoulli response (brms package) was fitted with a random intercept for dyad to test whether the type of event (tension after aggression vs. tension without prior aggression) predicted the occurrence of bystander intervention. Weakly informative normal priors (mean = 0, SD = 2) were used for regression coefficients, reflecting an expectation of small-to-moderate effects on the logit scale while allowing the data to dominate the inference (Gelman et al, 2008). Predicted probabilities of bystander intervention were visualized using model-based estimates and 95% credible intervals derived from the Bayesian GLMM.

To examine the direct probabilistic assessment of both the direction and magnitude of the effects of both models, posterior samples of the intervention coefficient were extracted, and two quantities were calculated: (i) the posterior probability that interventions reduced aggression, computed as the proportion of posterior samples where the coefficient was negative; and (ii) the posterior probability of a meaningful effect, defined as the proportion of posterior samples for which the odds ratio was less than 0.5.

### Prediction 2: Is interventive tension by bystanders more directed at the initiators of the ongoing tension?

The distribution of interventions toward initiators versus receivers of tension was modelled using a binomial logistic regression. The outcome was the number of interventions directed at each target, and the total number of interventions was used as the number of trials. Predicted probabilities and 95% confidence intervals were derived from the model on the logit scale and back-transformed to probabilities. Statistical significance was assessed at a threshold of p<0.05.

## Results

Using 366 observation occurrences (number of times a group of elephants was found and followed) from the two seasons, 111 individuals were assigned individual IDs.

During video-coding across 30 hours of footage, we documented a total of 72 events. These included 50 events involving tension without prior aggression (TS) and 22 events involving tension following aggression (TC; considered immediately after aggression ceased). The events consisted of 55 distinct dyads. Across all 72 events, individuals played varying and multiple roles: 22 acted as initiators of tension or former aggressors, 24 as tension receivers or former victims and 11 as intervening bystanders in 16 interventive tensions. Overall, 33 unique individuals participated across all events.

### Prediction 1: Does interventive tension by bystanders decrease the likelihood that social tensions escalate into aggression?

The Bayesian GLMM showed that interventions reduced the odds of aggression by 92.8% (β = -2.64, 95% CrI [-5.23, -0.60]; Table S1 in supplementary material; Figure 1). Bayesian posterior analysis indicated that interventions almost certainly reduce aggression (posterior probability = 99.7%). Moreover, there is a 97% probability that the reduction is substantial, corresponding to at least a 50% decrease in the odds of aggression.

**Figure 1.**
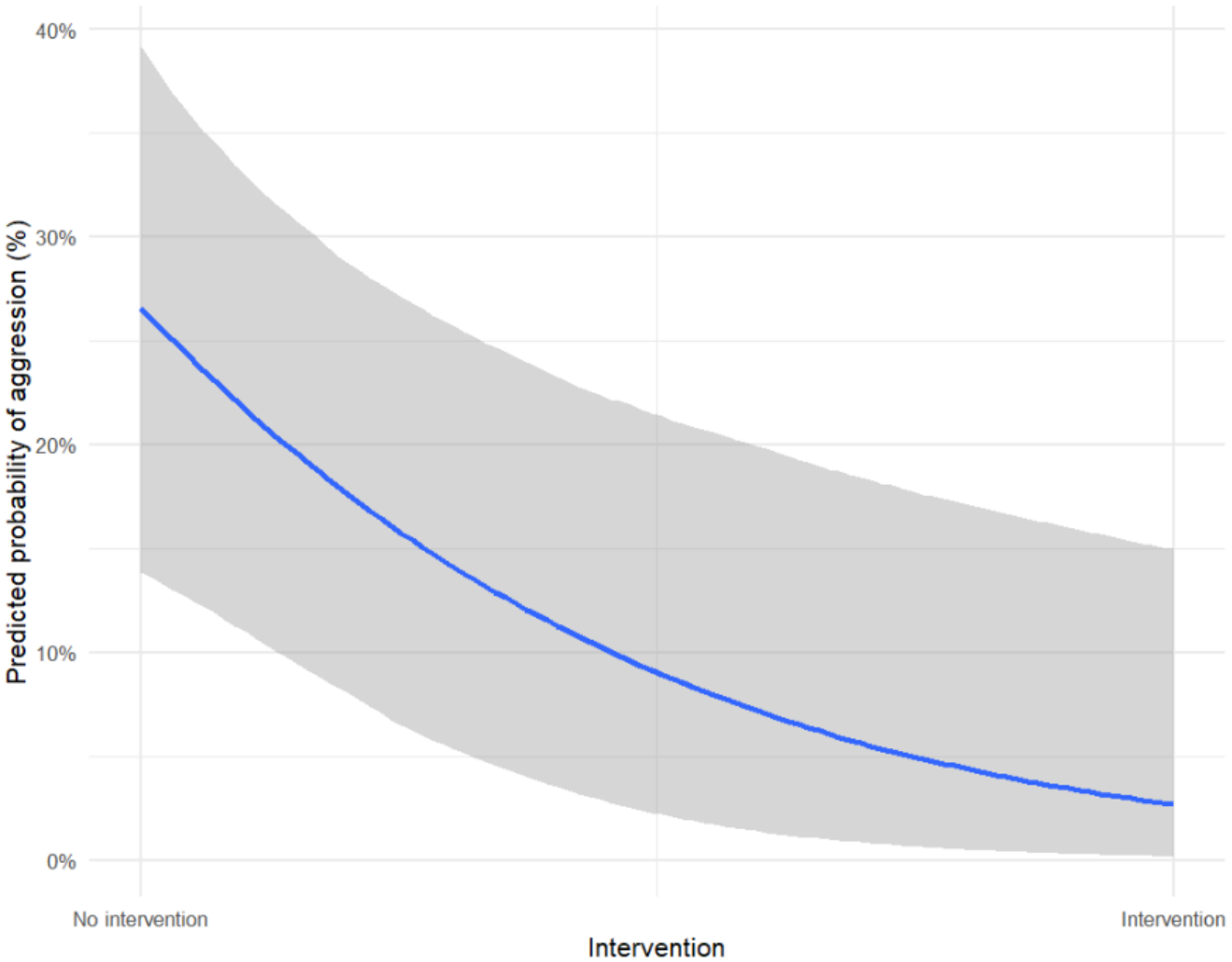
Predicted probabilities of aggression in cases of interventive tension by bystanders and cases with no intervention in ongoing tensions. Intervention by bystanders in others’ tensions was associated with a meaningful decrease in the predicted probability of overt aggression.

Predicted baseline probabilities of aggression varied moderately across dyads [sd(Intercept) = 0.51; Table S1b in supplementary material]. Some dyads showed consistently higher posterior probabilities of aggression, although most credible intervals overlapped, suggesting that strong between-dyad differences were limited (Figure 2).

**Figure 2.**
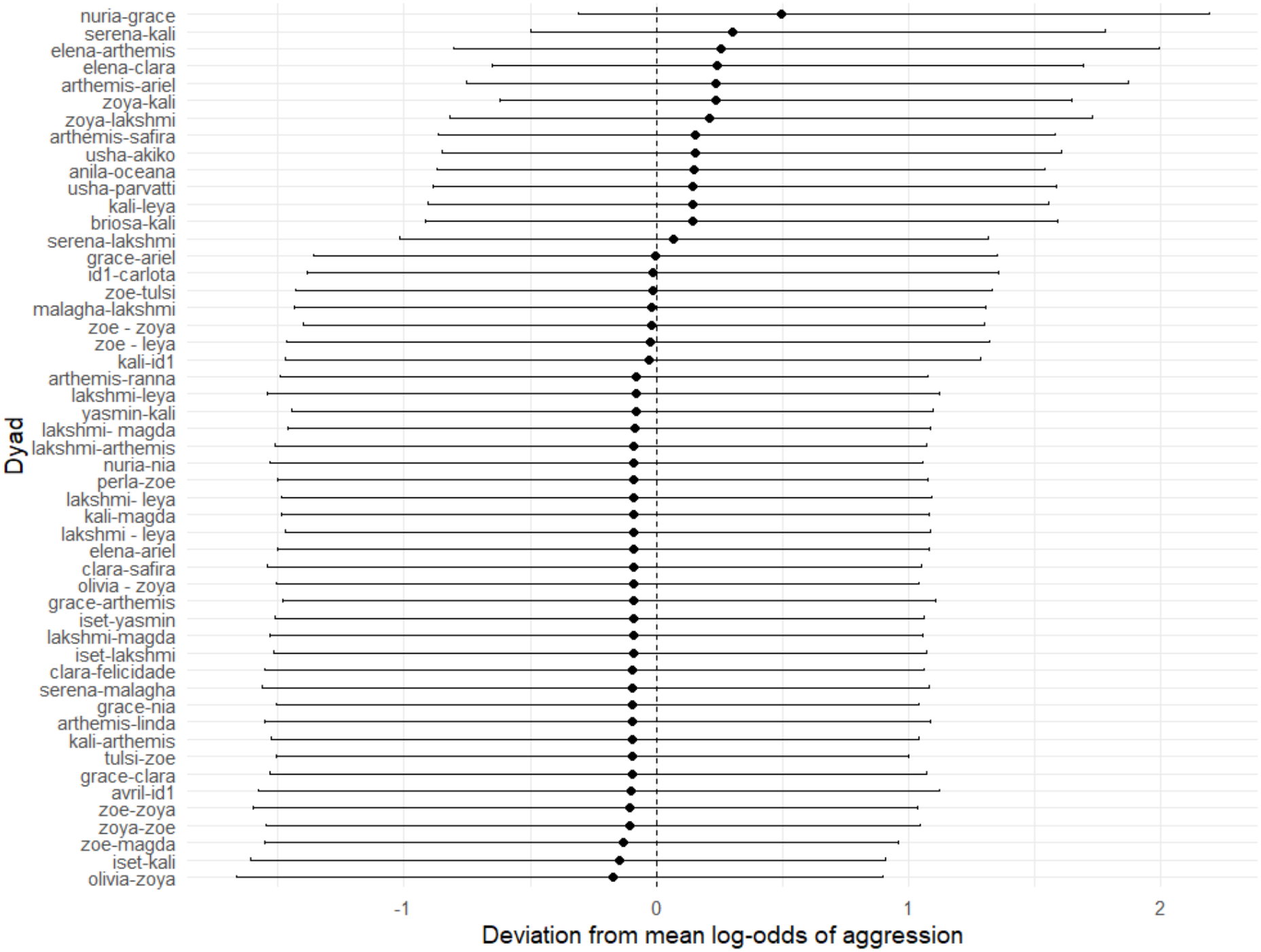
Dyad-level variation in aggression. Each dot represents the posterior mean of the dyad-level random intercept (log-odds of aggression), and the vertical line indicates the population-level baseline (overall mean intercept).

Regarding whether event type influenced the probability of intervention, the Bayesian model indicated a slightly lower predicted probability for TS events (posterior mean log-odds = −0.79, 95% CrI = −2.95 to 1.06; Table S2 in supplementary material), but the credible interval spans zero. Therefore, there is no meaningful evidence that intervention likelihood differs by event type (Figure 3). The posterior analysis suggested a moderate tendency for tension events without prior aggression (TS) to be less likely to receive bystander interventions compared to tension events following aggression (TC; posterior probability = 78.5%). The probability that this reduction was substantial (odds ratio < 0.5) was only 52%, indicating considerable uncertainty about the effect size.

**Figure 3.**
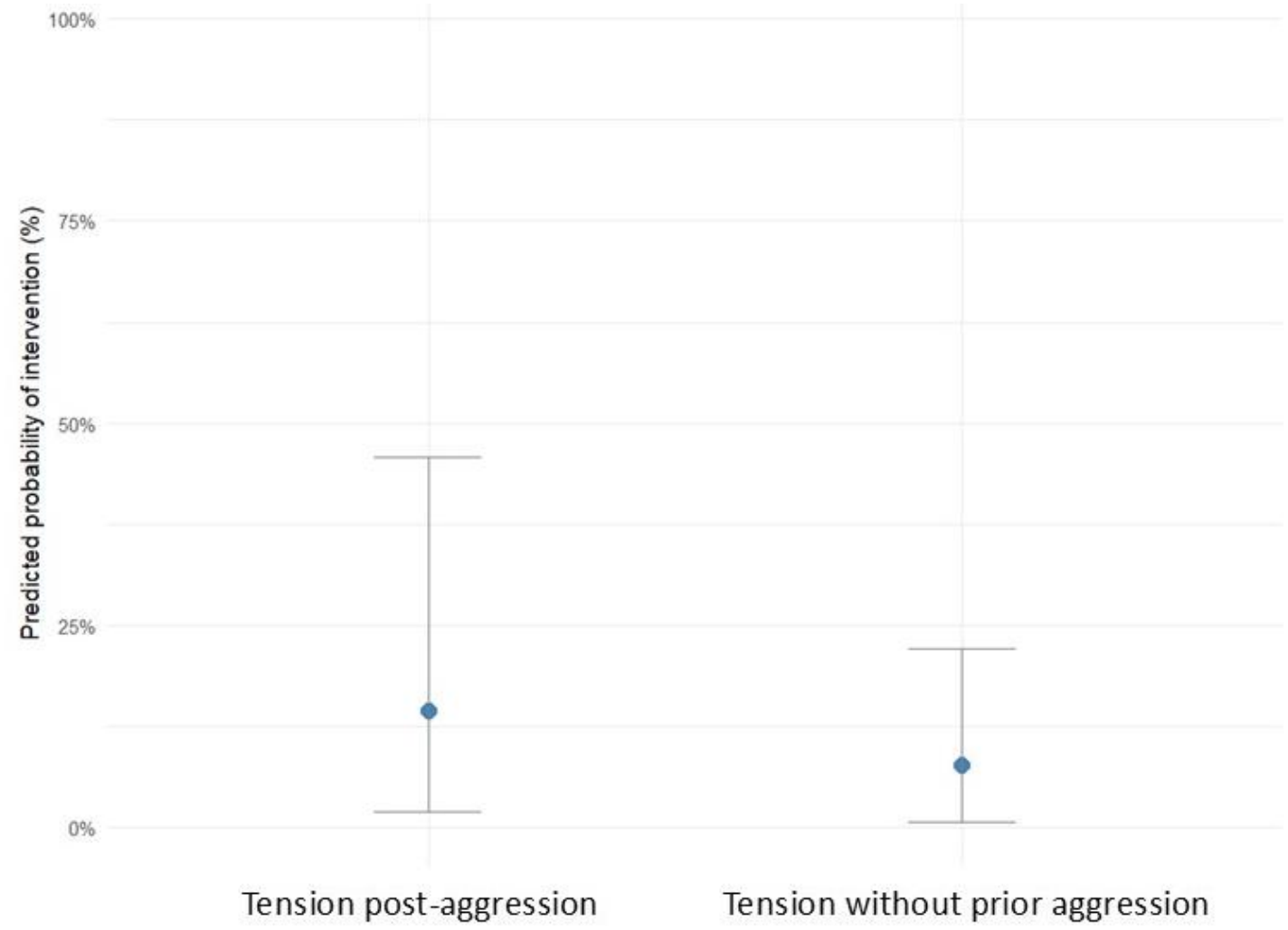
Predicted probabilities of interventive tension by bystanders in tensions following an aggression and in tensions with no prior aggression. Values are expressed with 95% credible intervals.

### Prediction 2: Is interventive tension by bystanders more directed at the initiators of the ongoing tension?

A binomial logistic regression indicated that 68.8% of interventions were directed toward tension initiators (E=0.7885, p=0.144; Table S3 in supplementary material), although not significantly at the threshold of 0.05 (Figure 4).

**Figure 4.**
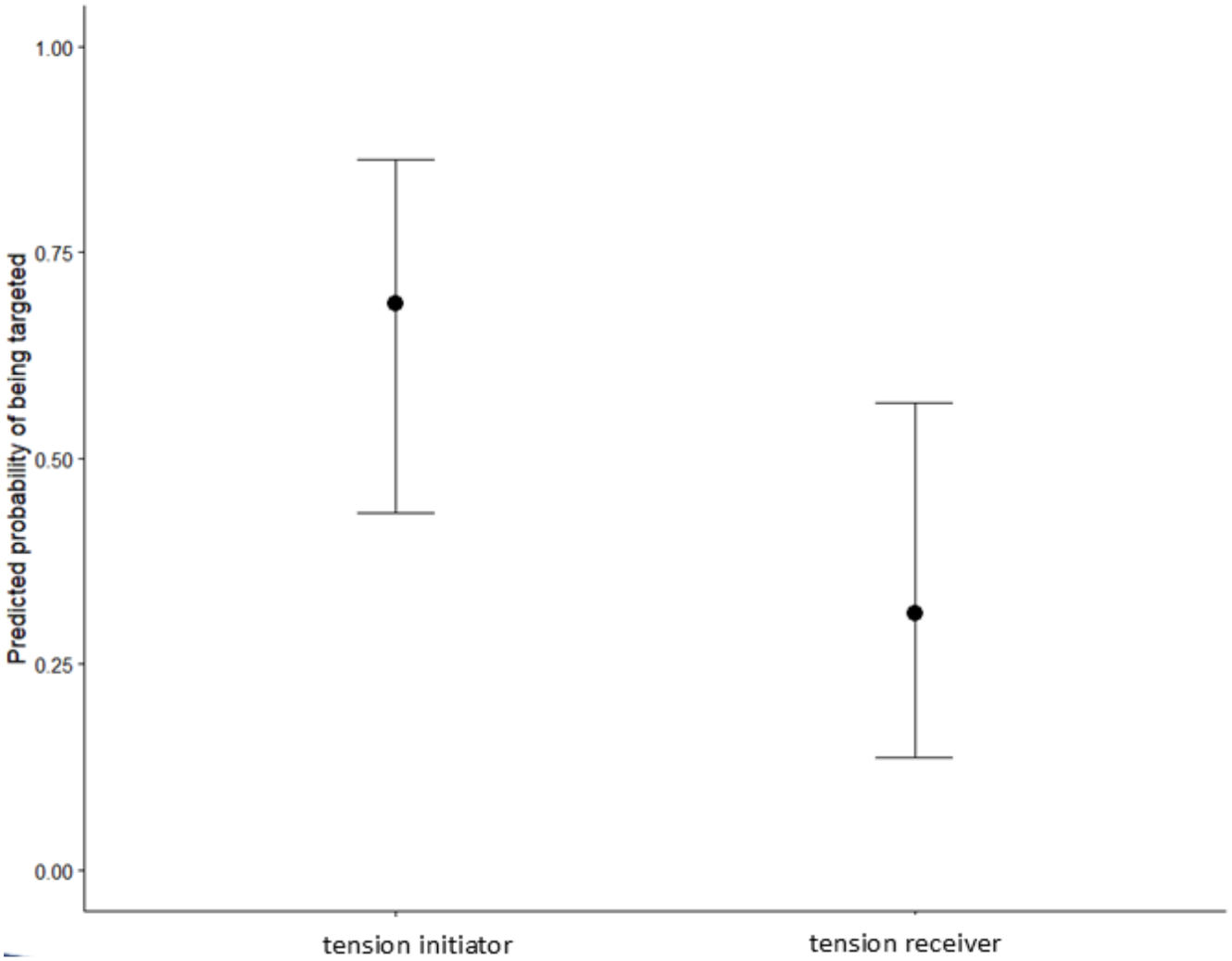
Predicted probabilities of targeting the initiator and the receiver of the ongoing tension during interventive tension by bystanders. Values are expressed with 95% confidence intervals.

## Discussion

Our observations of a free-ranging Asian elephant population showed that interventions through tension by bystanders on ongoing tensions substantially reduced the odds of aggression by 92.8% (Figure 1). Some dyads were slightly more prone to tension than others; however, the results showed no meaningful deviation from the population-level baseline, suggesting that dyad identity did not influence the overall pattern. This finding is consistent with the possibility of interventive tension having a functional significance of conflict control within the population. Previous studies reported bystanders as having an important role in managing and reducing others’ aggressive interactions during active fights, as seen in pig-tailed macaques (Flack et al, 2005) and chimpanzees (von Rohr, 2012).

The probability of intervention was slightly higher in tensions after conflicts than for tensions without prior aggression (Figure 3), but the difference was not statistically meaningful. A stronger response to post-conflict tensions is expected, as aggressions represent clear social disruptions that have a pronounced impact on both the individuals involved and surrounding group members (Shino and Sciarretta, 2015), making them more noticeable. It is therefore plausible that post-aggression tensions attract more attention from bystanders. Nevertheless, our results provided no credible evidence that the likelihood of intervention differs meaningfully between the types of tension (after aggression and without aggression). This suggests that bystanders may be sensitive enough to others’ more subtle social discomfort, intervening before tensions escalate into overt aggression.

The results showed that bystanders tended to target the initiators of tension more often than the receivers, though this effect did not reach statistical significance (p>0.05). The predicted probability of targeting the initiator was 68.8% (Figure 4). The lack of significance may have been influenced by sample size or relationship patterns (Singh and Boomsma, 2015). For example, bystanders may intervene more frequently when close friends are involved (e.g. rhesus macaques: Kaplan, 1975; plain zebras: Schilder, 1990), a potential factor that cannot be ruled out without relationship assessment in Asian elephants. It is also important to acknowledge the individual non-independence in this analysis, as it may allow certain individuals to exert a stronger influence on the observed patterns. In this study, all tension cases that escalated into aggression involved the tension initiator becoming the subsequent aggressor within the same dyad. The patterns of interventive tension by bystanders could be driven by different motivations, ranging from preventing the initiator from becoming the aggressor and thereby preventing escalation (i.e. prosociality) to self-interested purposes, such as reinforcement of dominance. Although interventions in others’ tensions may provide fewer dominance benefits than interventions in fights, dominance could still contribute to the observed patterns in Asian elephants of bystanders’ targeting of tension initiators or receivers. A recent study suggested a resolved but weakly structured within-clan dominance order in Asian elephants in the broader study population (Nandini et al, 2025). Therefore, considering the potential benefits for the intervening bystander is important to distinguish whether interventions are primarily self-interested (e.g. to gain dominance) or motivated by prosocial aims to protect others (Beisner and McCowan, 2013). On the other side, studies have suggested that the network of social power in rhesus macaques and pigtailed macaques supports policing as a societal stabilizing mechanism, whereby more powerful individuals may provide more effective and less costly policing (Flack et al, 2005; Beisner et al 2016).

Interestingly, targeting the receiver of the ongoing tension seemed to have also de-escalated the situation: none of these cases ended in aggression among the involved individuals (i.e. tension initiator, tension receiver, intervening bystander). A possible explanation is that interventions toward receivers may promote avoidant behaviours, reducing direct interaction with both the initiator and the bystander, and thereby diffusing tension. Avoidance was reported as post-conflict strategies in victims of a fission-fusion species (e.g. rooks: Benkada et al, 2020) and, therefore, it is possible that it also applies to tensions in elephants.

Our research extends the study of conflict control to a long-lived, social and non-primate species. The patterns are consistent with policing-like conflict management, although they do not demonstrate it. Interventions in ongoing aggressive interactions have been documented across several group-living primate species, despite wide variation in their social organizations: female or male philopatry, despotic or egalitarian structures, and multimale-multifemale groups or one-male units. Interventions from dominant individuals, suggestive of policing, have been reported in rhesus macaques (Beisner et al, 2016), pig-tailed macaques (Flack et al, 2005) and captive chimpanzees (von Rohr, 2012). Mountain gorillas, captive golden monkeys and semi-ranging Tonkean macaques have also been observed intervening in aggressive interactions (Sicotte, 1995; Watts, 1996; Ren et al, 1991; Petit and Thierry, 1994). Interestingly, in captive orangutans, observational reports also showed interventions in aggressive interactions by attempting to separate opponents (Zucker, 1987; Tajima and Kurotori, 2010). Although these observations are limited, they raise the possibility that even species often regarded as semi-solitary in the wild may possess the cognitive and/or affective machinery required for peacekeeping which may be dependent on the context and conditions (such as under shared, limited space).

Beyond primates, findings in semi-captive zebras suggested kinship and social closeness as the primary drivers of interventions (Schilder, 1990). Interventions have also been observed in fallow deer (Jennings et al, 2009; 2011). Fight intervention was associated with an increase in the intervener’s rank early in the breeding season and accounted for increased mating success, but intervention behaviour was random regarding the identity of group members (Jennings et al, 2011). The authors argued that these results can be explained without resorting to complex cognitive processes, such as tracking intricate relationships or understanding others’ social standing within the group (Jennings et al, 2011). Together, these findings illustrate that intervention behaviour occurs across different social systems and may serve different functions such as kin support, rank acquisition or conflict reduction.

As in the above-mentioned studies, discussions of conflict control via policing have focused almost exclusively on active fights. Our results on Asian elephants suggest the possibility of policing mechanisms occurring outside of the context of aggressive interactions by considering tensions - more subtle expressions of agonism or social discomfort. Intervening in social tensions may represent a more effective form of conflict control, as they have the potential to prevent aggression before it occurs, avoiding the higher costs associated with fighting. At the group level, they may be beneficial, as preventing conflicts before they erupt can directly reduce the spread of aggression within a group, clan, or population. From a cognitive perspective, intervening in third-party tensions may reflect a sensitivity to others’ emotional states and/or an understanding of the social significance of others’ contexts and social roles.

Extending this research to social tensions may open avenues for investigating conflict management and policing-like strategies. Understanding intervention patterns can help clarifying whether they constitute policing, and, in turn, how far conflict management in non-human animals reflect elements of community concern. These ideas have been discussed for primates (Flack and de Waal, 2000) but are often overlooked in non-primate species. Continuing to incorporate other complex, highly social taxon, such as elephants, is fundamental to understanding how biology has shaped the development of complex social systems. Finally, it is important to acknowledge that the sample size is a limitation of the present study and caution is required. Furthermore, the individual non-independence in the analysis of prediction 2 constitutes a further methodological limitation. Additional research is necessary to understand and generalize current findings. In addition, factors such as social relationships and dominance status can pointedly influence the interpretation of the results (Beisner and McCowan, 2013).

## Conclusions

This study found that interventive tensions from bystanders during ongoing others’ tensions meaningfully reduced the likelihood of escalation into aggression in Asian elephants. This may play a crucial role in conflict control, suggesting a preventive function. Prevention, in turn, may represent a more effective and potentially cognitively sophisticated form of conflict management. Taken together, these findings are consistent with the possibility of a policing-like strategy in wild Asian elephants in which individuals manage others’ conflicts through interventive tension. This study extends the investigation of conflict management and interventions to a highly social, long-lived, non-primate species, whose insights offer a basis for broader comparative research on policing.

## Acknowledgements

This research was funded by the Portuguese Foundation for Science and Technology (FCT) by the fellowship to S. Vilela (2021.06537.BD) and the Japan Society for the Promotion of Science (JSPS KAKENHI 24H02200) and by the Japan Science and Technology Agency (JST FOREST program JPMJFR221I) to S. Yamamoto. The field trips in India also received funding from the Division of Graduate Studies (DoGS) from Kyoto University.

We thank the Principal Chief Conservator of Forests (Wildlife) & Chief Wildlife Warden, Karnataka and to the Conservator of Forests & Field Director, Project Tiger, Bandipur for granting permission to conduct research at Bandipur National Park in India. We extend our appreciation to the Gundre Range Forest Office for their support at the field site. We are grateful to Dr. Nachiketha Sharma for valuable help with logistics and to Dr. Nishant Srinivasaiah for useful discussions. In addition, we thank the research staff of Mudumalai Research Station for their support during field trips. We would like to express our gratitude to Mr. Karunakaran, Mr. Subhash Thayullathil and Mr. Nanjappan for their valuable support and assistance throughout fieldwork. Furthermore, we thank Mr. Karunakaran, Ms. Chandrika, Mr. Srikanth, Mr. Shrijeeth, Ms. Pooja and Ms. Ashwini for their help with arrangements and logistics on the field site. RS was National Science Chair (Anusandhan National Research Foundation, New Delhi) during the tenure of this study. Finally, we are very grateful to all the elephants observed and included in this study.

