## Supplementary material for "Intervention in social tension: a potential aggression prevention strategy in Asian elephants"

**Table S1.** Outcome of the Bayesian GLMM using a Bernoulli distribution. **a)** Interventive tension was set as a fixed effect and aggression as the response variable. **b)** Dyad was included as random effects.

**a)**

| Terms | Estimate | Est.Error | l-95% CI | u-95% CI | Rhat | Bulk_ESS | Tail_ESS |
|---|---|---|---|---|---|---|---|
| Intercept | -1.050 | 0.350 | -1.800 | <0.001 | 1.000 | 10185 | 7224 |
| Intervention | -2.640 | 0.180 | -5.230 | 0.994 | 1.000 | 20563 | 8602 |

**b)**

| Dyad | Estimate | Est.Error | l-95% CI | u-95% CI | Rhat | Bulk_ESS | Tail_ESS |
|---|---|---|---|---|---|---|---|
| sd (Intercept) | -0.510 | 0.390 | 0.020 | 1.460 | 1.000 | 5071 | 6581 |

**Table S2.** Outcome of the Bayesian GLMM using a Bernoulli distribution. **a)** Type of tension was set as a fixed effect and interventive tension as the response variable. **b)** Dyad was included as random effects.

**a)**

| Terms | Estimate | Est.Error | l-95% CI | u-95% CI | Rhat | Bulk_ESS | Tail_ESS |
|---|---|---|---|---|---|---|---|
| Intercept | -1.870 | 0.960 | -3.980 | -0.200 | 1.000 | 10480 | 8077 |
| Tension type | -0.770 | 1.000 | -2.910 | 1.030 | 1.000 | 8409 | 7679 |

**b)**

| Dyad | Estimate | Est.Error | l-95% CI | u-95% CI | Rhat | Bulk_ESS | Tail_ESS |
|---|---|---|---|---|---|---|---|
| sd (Intercept) | 2.390 | 1.180 | 0.510 | 5.250 | 1.000 | 2553 | 3001 |

**Table S3.** Outcome of the binomial logistic regression on the distribution of interventions toward initiators versus receivers of tension.

| | Estimate | Std. Error | z value | p value |
|---|---|---|---|---|
| Intercept | 0.789 | 0.539 | 1.462 | 0.144 |
